# Spatiotemporal Mapping of Inner Ear Audiovestibular Dysfunction in a Murine Model of Lassa Fever

**DOI:** 10.64898/2026.11.30.770277

**Authors:** Marina Hosotani Saito, Takeshi Saito, Kirsten Littlefield, Rebecca Cook, Junki Maruyama, Slobodan Paessler, Tomoko Makishima

## Abstract

Hearing loss and balance dysfunction are prevalent sequelae of Lassa fever (LF), affecting up to one-third of those during the convalescent phase of Lassa virus (LASV) infection. While these symptoms are staples of inner ear disease, the underlying mechanism of LASV-induced inner ear pathology remains unclear. Three-dimensional histopathological analysis of the tissue-cleared temporal bones of LF model mice revealed the spatio-temporal LASV distribution and tissue damage within the inner ear. During the acute phase of infection, LASV antigens were localized primarily to the vasculature, and to a lesser extent to vestibular hair cells and vestibular ganglion cells (VGCs). In the convalescent phase of infection, LASV antigens were broadly distributed throughout the inner ear structures including the stria vascularis, vestibular sensory epithelia, spiral ganglion cells (SGCs), and cochlear and vestibular nerves. The viral distribution aligned with degeneration of SGCs and a reduction in neurofilament integrity along both auditory and vestibular neuronal populations. Based on these findings, we propose a biphasic mechanism of LASV entry and spread within the inner ear: (1) primary infection of vascular endothelial cells within the cochlear and vestibular microvasculature, followed by (2) secondary neuronal invasion via retrograde axonal transport, exacerbated by T cell–mediated inflammatory responses. Additionally, we identified persistent LASV infection within VGCs, suggesting a potential viral reservoir that may contribute to the chronic audiovestibular sequelae observed in LF survivors. Collectively, these findings define a novel pathophysiological model of LASV-induced inner ear injury and provide a platform for future studies aimed at identifying therapeutic interventions to prevent or mitigate long-term sensory deficits following LF.

## Introduction

Lassa fever (LF) is a viral hemorrhagic fever endemic to West African countries and is caused by the infection with Lassa virus (LASV), a member of the family *Arenaviridae* ^1^. While the majority of LASV-infected individuals remain asymptomatic or develop only mild symptoms ^1^, a considerable proportion of survivors experience long-term audiovestibular sequelae ^2^ . In the convalescent phase, up to 50% of patients report vestibular symptoms, and approximately one-third develop sensorineural hearing loss (SNHL) ^1,3,4^. The LASV-induced deafness is typically irreversible, without an effective treatment available. These sequelae impose a substantial social and economic burden on the affected populations ^5^. Considering the risk of widespread LASV epidemic driven by human migration and travel ^6^, there is a crucial need of elucidating targets for prevention and treatment of these sequelae.

In humans, infection with common viruses such as cytomegalovirus ^7^ , varicella-zoster virus (VZV) ^8^, measles virus ^7,9^, mumps virus ^10^, and herpes simplex virus (HSV) ^11^ are also known to cause hearing and balance dysfunction. The associated type of hearing and balance dysfunction as well as the mechanism leading to these symptoms vary ^7,9^. The underlying pathophysiological mechanisms of these virus-induced audiovestibular dysfunction are speculated as neuritis affecting the eighth cranial nerve ^9,12,13^ , immune-mediated vasculitis compromising cochlear or vestibular blood supply ^14^, and/or direct cytopathic effects on sensory hair cells ^9^ . LASV-induced hearing and balance dysfunction emerges during the convalescent phase ^4^, suggestive of the host immune response playing a role in its pathogenesis ^15–17^.

Murine models of LF are unique in that they can reproduce symptoms and signs as those in humans, likely sharing the same pathophysiological mechanisms. Stat1^-/-^ mice infected with LASV developed sensorineural hearing loss and vestibular dysfunction, accompanied by hemorrhage and T-lymphocyte–mediated inflammation in both the cochlear and vestibular structures during the convalescent phase of infection ^15–17^. However, a global understanding of the pathophysiology of LASV infection remains unexplored, thus our murine model of LF remains to be the most valuable tool to study and understand the mechanisms of pathogenicity in the inner ear.

In this study, tissue clearing and three-dimensional (3D) reconstruction techniques were used to visualize and define the pathology of LASV infection in the inner ear within the whole temporal bone. This methodology enables comprehensive spatial analysis of the viral distribution and associated structural damage within the inner ear, surpassing the limitations of conventional two-dimensional histological approaches. By capturing the spatiotemporal dynamics of LASV-induced inner ear changes, our findings provide novel mechanistic insights and establish a platform for further investigations of inner ear dysfunction.

## Materials & Methods

### Lassa Virus (LASV)

LASV strain LF2350 was isolated from a non-fatal human case of LF during a 2012 outbreak in Sierra Leone. The virus was propagated in Vero cells maintained in Dulbecco’s modified Eagle medium supplemented with 10% fetal bovine serum (FBS) and 100 U/mL of penicillin–streptomycin. The virus-containing cell culture supernatant was stored in -80°C freezer until use. Virus titer was determined by plaque assay described previously ^15,18^. Briefly, confluent monolayers of Vero cells in 12-well plates were inoculated with 100 µL of 10-fold diluted virus and incubated for 30 minutes at 37°C in CO_2_ incubator. After washing out the inoculum, each well was overlaid with minimum essential medium containing 2% FBS, 1% penicillin-streptomycin, and 0.6% tragacanth (Sigma). Following a 7-day incubation, cells were fixed with 10% formalin and stained with Crystal Violet. Viral titers were represented as plaque forming unit (PFU). All research involving LASV was approved by the Institutional Biosafety Committee at the University of Texas Medical Branch (UTMB) and conducted in a biosafety level 4 (BSL-4) facility at Galveston National Laboratory at UTMB in accordance with institutional and federal regulations.

### Virus challenge

Animal experiments were approved by the Institutional Animal Care and Use Committee of UTMB and compliant with the animal use guidelines of the National Institutes of Health. Ten female 129S6/SvEv-*Stat1^tm1Rds^*^-/-^ (Stat1^-/-^) mice (Taconic catalog #2045-F) at 13–14 weeks of age were infected intraperitoneally with 10^3^ PFU LASV strain LF2350 in 100µL phosphate-buffered saline (PBS). Animal identification and body temperature measurement were conducted using subcutaneously implanted BMDS IPTT-300 transponders and a DAS-8027 transponder reader (Avidity Science). Body weights were measured with a CX1201 Portable Scale (Ohasu). The animals were monitored daily for 35 days post-infection, or humanely euthanized if they were not able to access their food or water, or showed more than 25% body weight loss from their baseline measurement at the time of virus challenge. The clinical score was determined using the following criteria, 0: Normal, 1: one disease sign, 2: two or more disease signs, 3: a score of 2 plus 1 additional clinical sign and/or >15% weight loss, 4: >25% weight loss, labored breathing, partial paralysis, paralysis, bleeding, 5: Dead. The mice were checked daily for behavior of auditory dysfunction by Preyer reflex, and vestibular dysfunction including head bobbing, head tilting, circling, and unstable gait. Female Stat1^-/-^ mice at 12 weeks of age injected with PBS were used as controls.

### Tissue clearing and 3D imaging

The temporal bones were dissected and fixed in 10% neutral-buffered formaldehyde for at least 1 week. After removal of surrounding soft tissues, the specimens were decalcified in 0.1 M ethylenediaminetetraacetic acid (EDTA) for > 4 days at room temperature. Tissue clearing was performed using a modified Sca*l*e/S protocol, based on the method described by Hama et al ^19^. Briefly, temporal bones were sequentially incubated in Sca*l*e S0, Sca*l*e A2, Sca*l*e B4, and Sca*l*e A2 solutions for 1 hour each at room temperature. This was followed by overnight incubation in Sca*l*e S4. After washing with PBS for 1 hour, the temporal bones were incubated with protein block (ab64226, Abcam, Cambridge, UK), followed by incubation with primary antibodies at 38℃ for 3 days. Following a 1-hour wash with AbSca*l*e Rinse, secondary antibody labeling was performed at 24℃ for 5 hours. After a PBS wash, the temporal bones were re-incubated in Sca*l*e S4 overnight at room temperature. Imaging was conducted using a ZEISS Z.1 Lightsheet microscope with a 5× objective lens (Carl Zeiss, Oberkochen, Germany). 3D reconstruction was carried out with Arivis Vision 4D software (Arivis). The images were acquired under the same conditions across all samples with exposure time (100 ms) and laser intensity (10%). After the initial labeling, some temporal bones were re-processed for a second round of labeling. The temporal bones were stripped by incubating with RevitablotTM Western Blot Stripping Buffer (MB-085-0050, Rockland immunochemicals, Gilvertsville, PA), washed with PBS, and incubated in Sca*l*e S4, followed by labeling with a second set of antibodies and re-imaging. All antibodies used for labeling are listed in Table 1.

**Table 1.** Antibodies used in this study. P-IHC, immunohistochemistry on paraffin-embedded tissue sections; LASV NP, Lassa virus nucleoprotein; Myo6, myosin VI; NFH, neurofilament heavy chain; Tubb3, βIII-tubulin.

| Primary antibody |  |  |  |  |  |  |  |
| Antigen |  | Cat. No | Source | Host | Dilution for lightsheet imaging | Dilution for P-IHC | Antigen retrieval |
|---|---|---|---|---|---|---|---|
| CD3 |  | MA1-90582 | Invitrogen, Carlsbad, CA | Rabbit | - | 1:100 | 10 mM citrate buffer (pH 6.0) |
| CD31 |  | AF3628 | R&D Systems, Minneapolis, MN | Goat | 0.1μg/ml | - | - |
| LASV NP |  | MA5-47026 | Invitrogen, Carlsbad, CA | Rabbit | 1:500 | 1:1000 | 10 mM citrate buffer (pH 6.0) |
| Myo6 |  | 25-6791 | Proteus Biosciences, Ramona, CA | Rabbit | 1:500 | - | - |
| NFH |  | PA5-143591 | Invitrogen, Carlsbad, CA | Goat | 1:500 | 1:2000 | Target Retrieval Solution (S1699, Agilent, Santa Clara, CA) |
| Tubb3 |  | GTX85469 | GeneTex, Irvine, CA | Chicken | 1:500 | - | - |
| Secondary antibody |  |  |  |  |  |  |  |
| Antigen | Label | Cat. No | Source | Host | Dilution for lightsheet imaging | Dilution for P-IHC |  |
| Chicken IgY | Alexa Fluor™ 594 | A-11042 | Invitrogen, Carlsbad, CA | Goat | 1:500 | - |  |
| Goat IgG | Alexa Fluor™ 568 | A-11057 | Invitrogen, Carlsbad, CA | Donkey | 1:500 | - |  |
| Rabbit IgG | Alexa Fluor™ 488 | A21206 | Invitrogen, Carlsbad, CA | Donkey | 1:500 | - |  |
| Goat IgG | Alkaline phosphatase | 26927 | Cell Signaling Technology, Danvers, MA | Horse | - | Undiluted |  |
| Rabbit IgG | Alkaline phosphatase | 18653 | Cell Signaling Technology,Danvers, MA | Horse | - | Undiluted |  |

### Histology

After imaging with the lightsheet microscope, the temporal bones were dehydrated, embedded in paraffin, thin sectioned at 4 μm onto slide glasses, and subjected to either H&E staining or immunolabeling using antibodies listed in Table 1. For immunolabeling, antigen retrieval was performed for 18 minutes in a rice cooker using the buffer specified for each antibody in Table 1. The sections were then incubated with primary antibodies, followed by incubation with alkaline phosphatase-conjugated secondary antibodies, developed with SignalStain^®^ Vibrant Red Alkaline Phosphatase Substrate Kit (#76713, Cell Signaling Technology, Danvers, MA), and counterstained with hematoxylin. The slides were observed and imaged with a Leica microscope, Nikon digital camera, and Nikon NIS-Elements software.

## Results

All LASV-infected Stat1^-/-^ mice developed symptoms and signs of acute disease, including scruffy coat and hunched posture with the onset of fever beginning at 5 days post-infection (dpi), followed by progressive weight loss (**Supplementary Figure 1**). Among the 10 LASV-infected Stat1^-/-^ mice, four (KLLASV01-M11, 12, 15, 16) survived the acute phase. Of these, three mice (M11, 15, 16) developed signs of imbalance around 21 dpi and exhibited hearing loss at each of their end points of the study at 35 dpi, 24 dpi and 31 dpi (**Table 2**). All mice that exhibited imbalance also had hearing loss. We defined 7–8 dpi as the acute phase and ≥ 30 dpi as the convalescent phase post-infection. A summary of the inner ear anatomy and structures examined in this study is provided in **Supplementary Figure 2**.

**Table 2.**
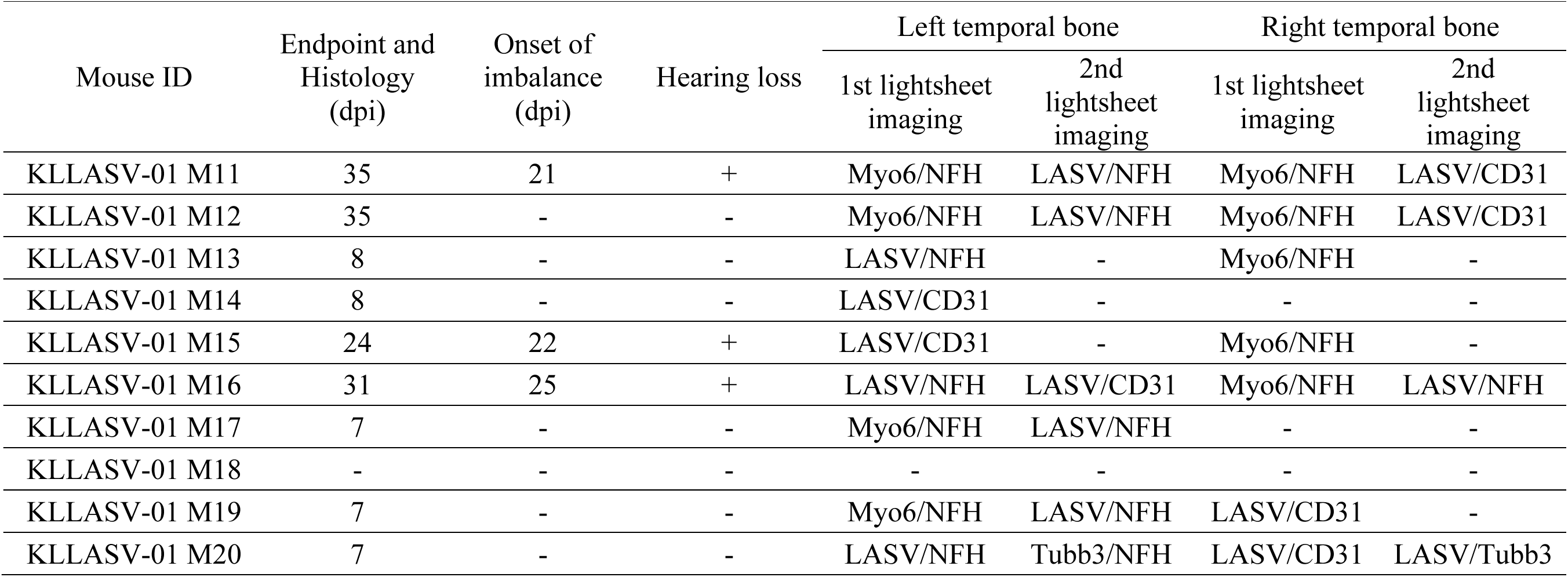
LASV-infected mice information: endpoint, hearing loss/imbalance, temporal bone histology. dpi, days post-infection; Myo6, myosin VI; NFH, neurofilament heavy chain; Tubb3, βIII-tubulin; LASV, Lassa virus.

| Mouse ID | Endpoint and Histology (dpi) | Onset of imbalance (dpi) | Hearing loss | Left temporal bone |  | Right temporal bone |  |
|  |  |  |  | 1st lightsheet imaging | 2nd lightsheet imaging | 1st lightsheet imaging | 2nd lightsheet imaging |
|---|---|---|---|---|---|---|---|
| KLLASV-01 M11 | 35 | 21 | + | Myo6/NFH | LASV/NFH | Myo6/NFH | LASV/CD31 |
| KLLASV-01 M12 | 35 | - | - | Myo6/NFH | LASV/NFH | Myo6/NFH | LASV/CD31 |
| KLLASV-01 M13 | 8 | - | - | LASV/NFH | - | Myo6/NFH | - |
| KLLASV-01 M14 | 8 | - | - | LASV/CD31 | - | - | - |
| KLLASV-01 M15 | 24 | 22 | + | LASV/CD31 | - | Myo6/NFH | - |
| KLLASV-01 M16 | 31 | 25 | + | LASV/NFH | LASV/CD31 | Myo6/NFH | LASV/NFH |
| KLLASV-01 M17 | 7 | - | - | Myo6/NFH | LASV/NFH | - | - |
| KLLASV-01 M18 | - | - | - | - | - | - | - |
| KLLASV-01 M19 | 7 | - | - | Myo6/NFH | LASV/NFH | LASV/CD31 | - |
| KLLASV-01 M20 | 7 | - | - | LASV/NFH | Tubb3/NFH | LASV/CD31 | LASV/Tubb3 |

Inner ear vasculature was visualized using anti-CD31 immunolabeling to endothelial cells, revealing a robust capillary network in the cochlea of control mice, as well as in acute-phase and convalescent-phase mice that developed neither hearing loss (HL) nor imbalance (IMB) (**Figure 1A–C, B’, C’**). In contrast, in convalescent-phase mice exhibiting both HL and IMB, poor imaging quality hindered the visualization and imaging of CD31 fluorescence. During the acute phase, LASV antigen was primarily localized within the cochlear vasculature including the stria vascularis (**Figure 1B–B”, F, M**), whereas during the convalescent phase, the viral antigen spread into the stromal regions of the stria vascularis (**Figure 1C–C”, D, G, H, N**). CD31 fluorescence intensity of the stria vascularis appeared weaker in LASV-infected mice compared to control mice (**Figure 1E–H**). In the convalescent-phase mice exhibiting HL and IMB, LASV distribution was notably more extensive (**Figure 1H, N**). We also observed that the stria vascularis was detached from the stromal structure in the mice with HL and IMB, while this was not observed in the mice without HL and without IMB (**Figure 1I–L, Supplementary Figure 3A**).

**Figure 1.**
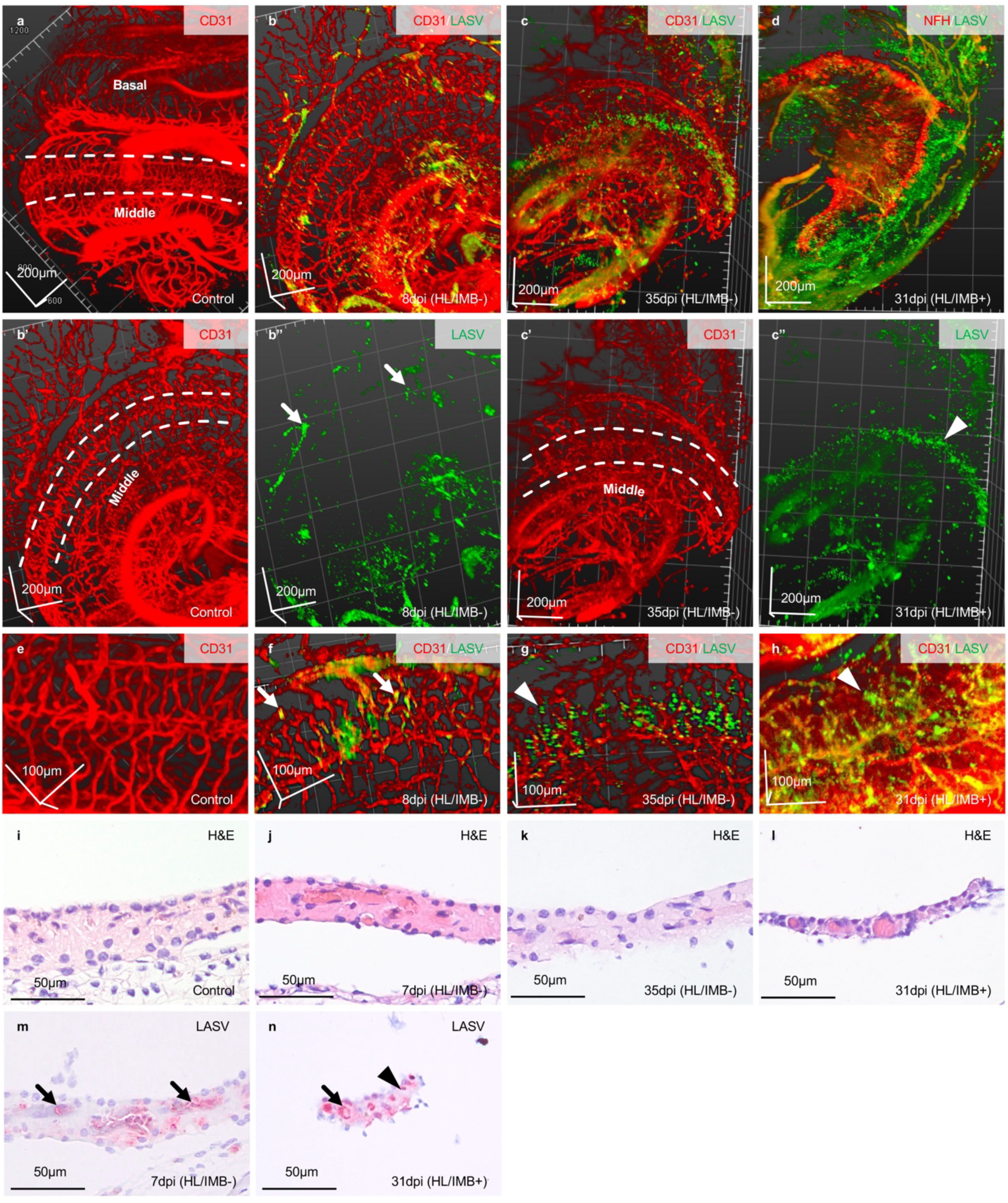
Lassa virus (LASV) distribution in the cochlear vasculature and stria vascularis. 3D low-magnification views of the vasculature (endothelial cells labeled with anti-CD31 antibody in red) and LASV antigen (in green). (A) Basal and middle turn of the cochlea in a control mouse. **(B–B”)** A LASV-infected mouse at 8 days post-infection (dpi), and **(C–C”)** a mouse at 35 dpi without hearing loss or imbalance (HL/IMB). **(D)** 3D low-magnification view of cochlear neuron fibers labeled with anti-neurofilament heavy chain (NFH) antibody (in red) and LASV antigen distribution (in green) in a LASV-infected mouse at 31 dpi with hearing loss and imbalance (HL/IMB). Stria vascularis in **(E)** control, **(F)** 8 dpi, **(G)** 35 dpi without HL/IMB, and **(H)** 31 dpi with HL/IMB. H&E-stained stria vascularis in **(I)** control, **(J)** 7 dpi, **(K)** 35 dpi without HL/IMB, and **(L)** 31 dpi with HL/IMB. Immunohistochemistry of LASV antigen (red) in the stria vascularis at **(M)** 7 dpi and **(N)** 31 dpi with HL/IMB. Dashed lines indicate stria vascularis region in the middle turn of the cochlea. Arrows, LASV in the vasculature. Arrowheads, LASV in the stroma.

LASV antigen was initially localized within the vasculature near the spiral ganglion cells during the acute phase (**Figure 2A, D, G–G”**), whereas during the convalescent phase, the antigen was observed in the spiral ganglion cells (SGCs) and cochlear nerve (CN) fibers (**Figure 2B, C, E, F, H–H”, I–I”**). Strong LASV signal was detected in SGCs of mice without HL or IMB, while degenerative changes and only slight LASV signal were observed in mice with HL and IMB (**Figure 2H’, 2I’**). Neurofilament heavy chain (NFH)-labeled neuron fiber density was reduced in mice with HL and IMB compared to other groups (**Figure 2J–M**). Histological sections confirmed substantial SGC degeneration in the HL and IMB group (**Figure 2N–Q**).

**Figure 2.**
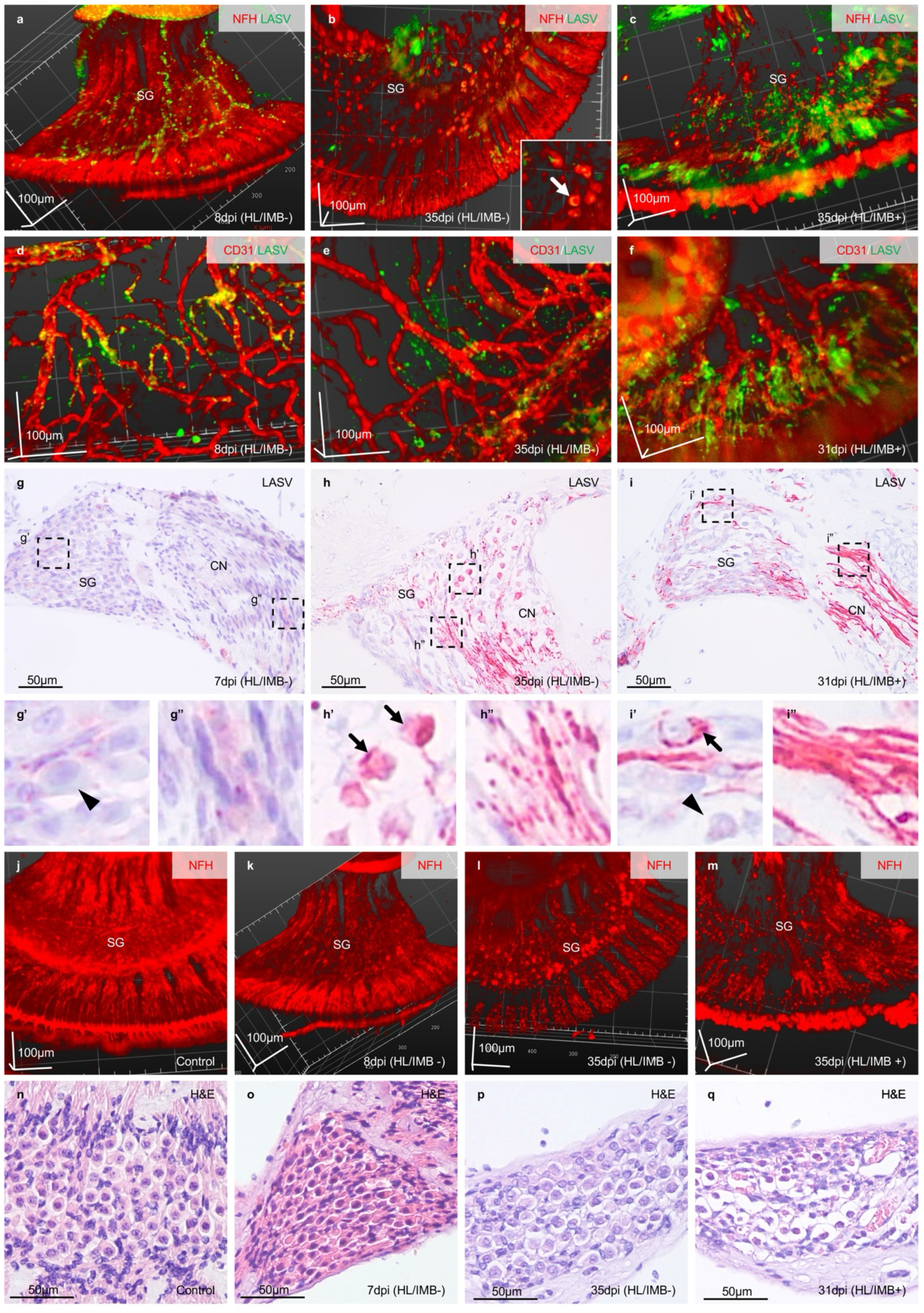
Lassa virus (LASV) distribution in spiral ganglion (SG). 3D view of the LASV antigen distribution in SG labeled with anti-NFH antibody in **(A)** a LASV-infected mouse at 8 days post-infection (dpi), **(B)** a mouse at 35 dpi without hearing loss or imbalance (HL/IMB), and **(C)** 35 dpi with HL/IMB. Inset in (B) shows spiral ganglion cells (SGCs). LASV distribution in SG vasculature at **(D)** 8 dpi, **(E)** 35 dpi without HL/IMB, and **(F)** 31 dpi with HL/IMB. Immunohistochemistry of LASV antigen (red) in SG and cochlear nerve (CN) fibers at **(G–G”)** 7 dpi, **(H–H”)** 35 dpi without HL/IMB, and **(I–I”)** 31 dpi with HL/IMB. Area in dashed lines in **(G–I)** are shown at higher magnification **(G’, H’, I’, G”, H’’, I”)**. NF density in the SG in **(J)** control, **(K)** 8 dpi, **(L)** 35 dpi without HL/IMB, and **(M)** 35 dpi with HL/IMB. H&E-stained SGCs in **(N)** control, **(O)** 7 dpi, **(P)** 35 dpi without HL/IMB, and **(Q)** 31 dpi with HL/IMB. Arrows, SGCs with high level of LASV antigen reactivity. Arrowheads, SGCs without LASV antigen reactivity.

In the vestibular organs, LASV antigen was detected within the vasculature during the acute phase (**Figure 3A, B**). In the convalescent phase, the antigen seemed to have migrated beneath the sensory epithelium and within the endolymph (**Figure 3C, D–D”, E–E’**), and was also observed in the vestibular nerve (VN) fibers and vestibular ganglion cells (VGCs) (**Figure 3F, G**). VN fibers with high expression of LASV antigen showed loss of NFH immunoreactivity (**Figure 3E–E’**). The vestibular ganglion consisted of a mixed population of both NFH-positive and NFH-negative ganglion cells (**Supplementary Figure 4**). During the acute phase, LASV antigen was predominantly localized in the capillaries (**Figure 4A, D, E**), with some presence in the VGCs (**Figure 4K**). In the convalescent phase, LASV antigen was observed in NFH-negative VGCs, more abundantly in mice with imbalance (Figure 4C, L) compared to mice without imbalance (**Figure 4B**). NFH localization in VGCs was fragmented during the convalescent phase, in contrast to the continuous and uniform expression during the acute phase (**Figure 4M–O**). Unlike SGCs, VGCs did not show substantial degeneration during the convalescent phase, despite the presence of hemorrhagic changes (**Figure 4F–I**). CD3⁺ T-lymphocyte infiltration into the vestibular ganglion was more prominent during the convalescent phase compared to the acute phase (**Figure 4P–R**).

**Figure 3.**
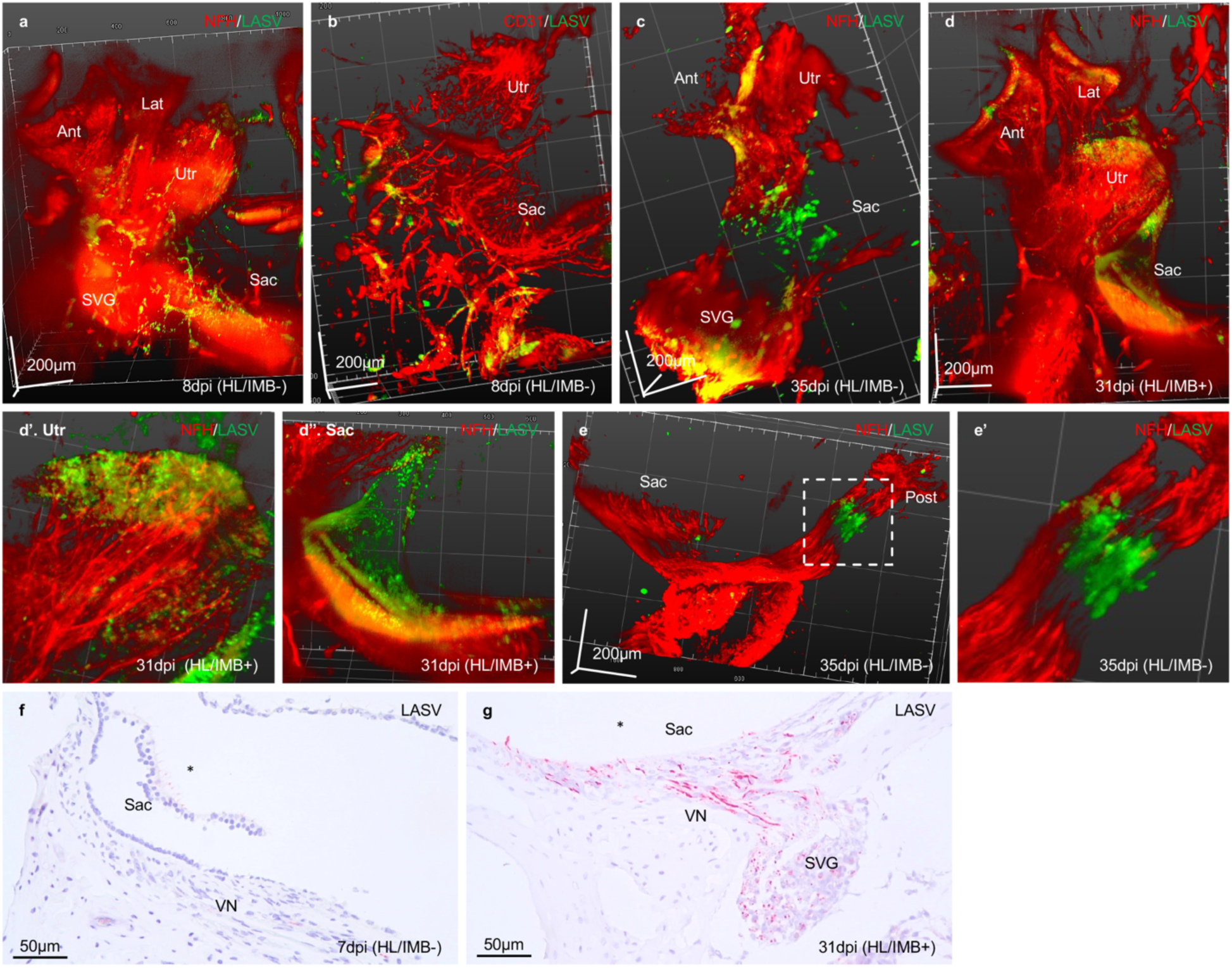
Lassa virus (LASV) distribution in the vestibular apparatus. LASV distribution in the cristae of the anterior (Ant), lateral (Lat), and posterior (Post) semicircular canals, maculae of the saccule (Sac) and the utricle (Utr), and the superior vestibular ganglion (SVG) are shown in 3D labeled with anti-neurofilament heavy chain (NFH) antibody. **(A)** control, **(B)** 8 days post-infection (dpi), **(C, E, E’)** 35 dpi without hearing loss and imbalance symptom (HL/IMB), and **(D–D”)** 31 dpi with HL/IMB. Utr and Sac in (D) are shown in higher magnification in (D’, D”). LASV distribution within the dashed line is shown in higher magnification in (E’). Note the low NFH antibody reactivity where LASV antibody reactivity is high. Immunohistochemistry of LASV (red) in Sac, vestibular nerve (VN) fibers, and SVG at **(F)** 7 dpi and **(G)** 31 dpi with HL/IMB. Asterisks indicate detached hair cell layers.

**Figure 4.**
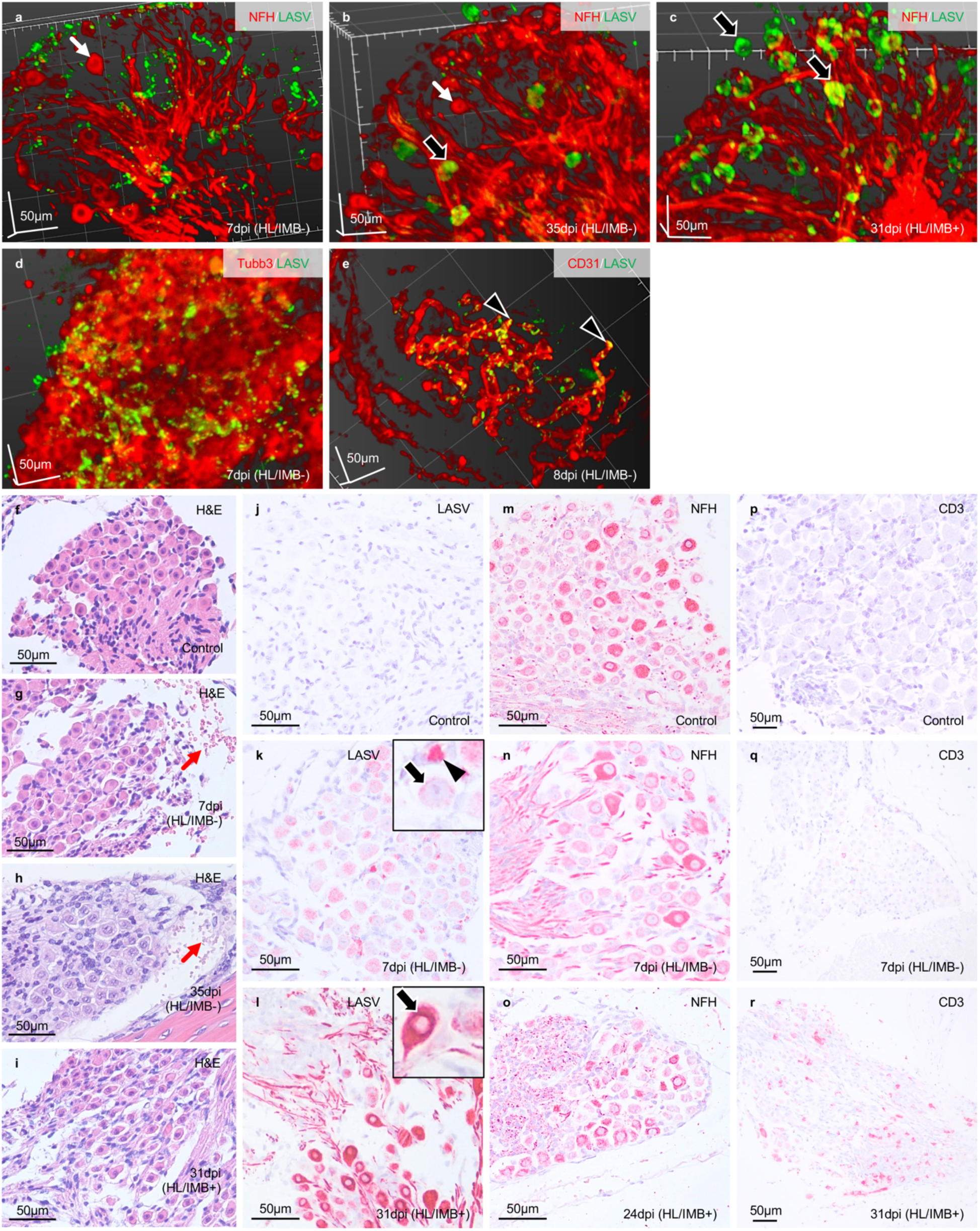
Lassa virus (LASV) distribution in vestibular ganglion. 3D view of LASV distribution in the superior vestibular ganglion (SVG) labeled with anti-neurofilament heavy chain (NFH) at **(A)** 7 dpi, **(B)** 35 dpi without hearing loss and imbalance symptom (HL/IMB), and **(C)** 31 dpi with HL/IMB. **(D)** 3D view of LASV distribution in the SVG labeled with anti-tubb3 antibody at 7 dpi. **(E)** 3D view of LASV distribution in the vasculature surrounding SVG at 8 dpi. H&E-stained SVG or inferior vestibular ganglion (IVG) in **(F)** control, **(G)** 7 dpi, **(H)** 35 dpi without HL/IMB, and **(I)** 31 dpi with HL/IMB. Immunohistochemistry of LASV in SVG or IVG of **(J)** control, **(K)** 7 dpi, and **(L)** 31 dpi with HL/IMB. Immunohistochemistry of NFH in SVG or IVG of **(M)** control, **(N)** 7 dpi, and **(O)** 24 dpi with HL/IMB. Immunohistochemistry of CD3-positive T-lymphocytes in SVG or IVG of **(P)** control, **(Q)** 7 dpi, and **(R)** 31 dpi with HL/IMB. White arrows, vestibular ganglion cells (VGCs) without LASV antigen. Black arrows, VGCs with LASV antigen. Red arrows, hemorrhagic pathology around SVG or IVG. Arrowheads, LASV antigen in the vasculature.

The cochlear hair cell architecture consists of a single row of inner hair cells (IHCs) and three rows of outer hair cells (OHCs) (**Figure 5A, E**). In the acute phase, this structure was well preserved (**Figure 5B, F**). In contrast, in the convalescent phase, the hair cells were observed detached and floating in the scala media (**Figure 5C, D, Supplementary Figure 3B–E**). The extent of the detachment was more pronounced in mice with hearing loss and imbalance (HL/IMB) compared to those without these symptoms. Notably, despite the detachment, the structural organization of inner hair cells (IHCs) and outer hair cells (OHCs) within the detached segment remained preserved (**Figure 5G, H**). In control mice, Tubb3^+^ CN fibers primarily projected to OHCs, whereas NFH^+^ fibers innervated both IHCs and OHCs (**Supplementary Figure 5**). In mice exhibiting HL/IMB, NFH^+^ CN fibers were not present in the normal location innervating OHCs but instead were scattered within the detached tissue fragment with hair cells (**Figure 5I–L**). In LASV-infected mice, NFH localization along CN fibers innervating the hair cells was fragmented, in contrast to the uniform expression observed in control mice (**Figure 5M–P**). LASV antigen was not observed in the hair cells of acute-phase mice (**Supplementary Figure 3F**).

**Figure 5.**
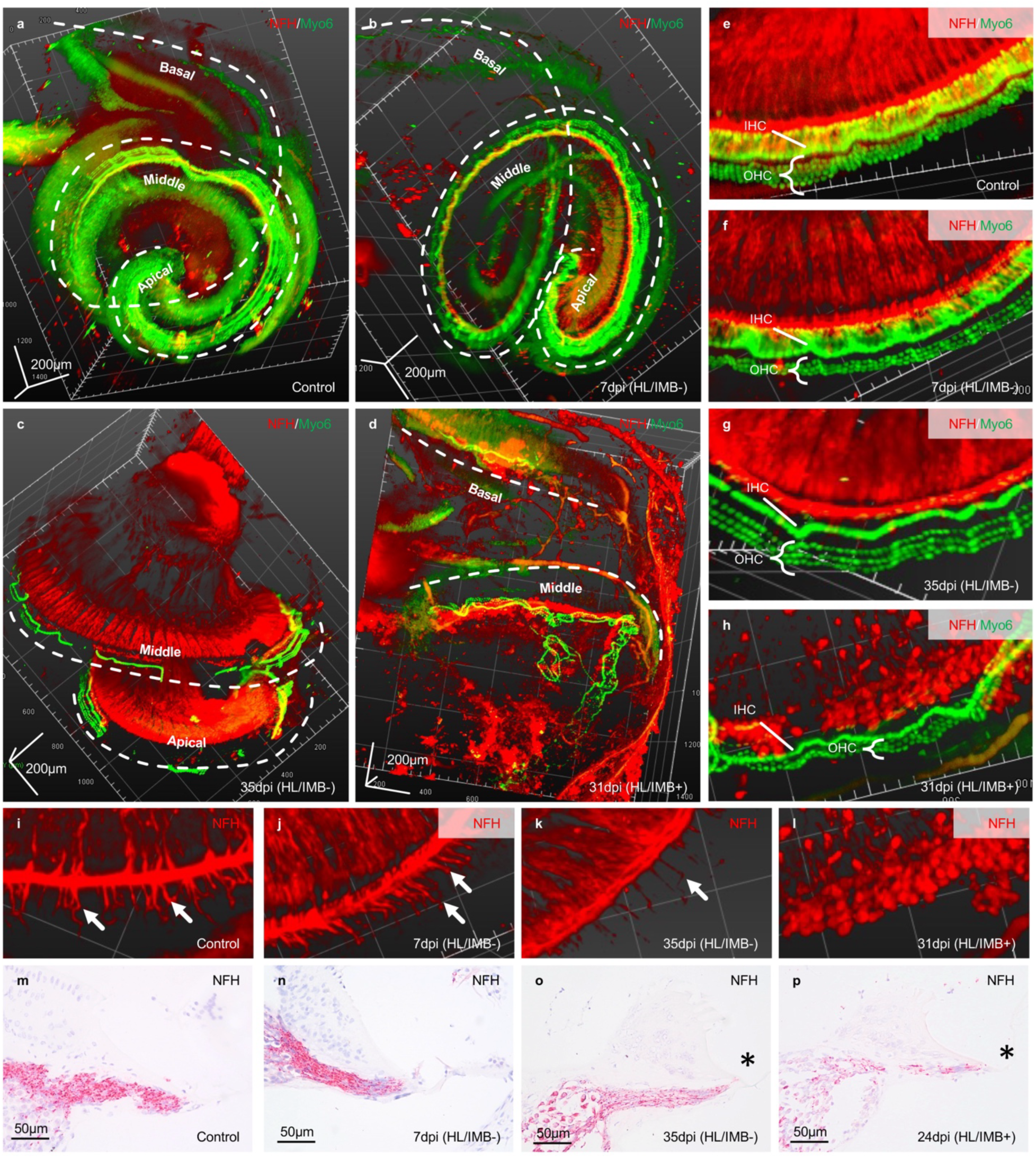
Cochlear hair cells and innervating neuron projections. 3D view of the cochlear inner and outer hair cells (IHCs and OHCs) in **(A, E)** control, **(B, F)** 7 dpi, **(C, G)** 35 dpi with no hearing loss or imbalance (HL/IMB), and **(D, H)** 31 dpi with HL/IMB. Middle cochlear turn is shown in higher magnification in **(E–L)**. Neurofilament heavy chain (NFH)-positive cochlear nerve (CN) projections innervating OHCs (arrows) in **(I)** control, **(J)** 7 dpi, **(K)** 35 dpi without HL/IMB, and **(L)** 31 dpi with HL/IMB are shown. Immunohistochemistry of NFH in CN fibers innervating hair cells of **(M)** control, **(N)** 7 dpi, **(O)** 35 dpi without HL/IMB, and **(P)** 24 dpi with HL/IMB. Asterisks indicate detached hair cell layers.

The architecture of the vestibular hair cells in the cristae of the semicircular canals and the maculae of the utricle and saccule was preserved across all groups, including both LASV-infected and control mice (**Figure 6A–K, Supplementary Figure 6**). In LASV-infected mice, the vestibular sensory epithelium was more prone to detachment during sectioning, although such detachment was not observed when imaging the whole temporal bone with the lightsheet microscope after tissue clearing (**Supplementary Figure 6)**. NFH^+^ VN fibers innervating vestibular hair cells were maintained across all groups (**Figure 6F, H, J, L**). Despite the preserved structural integrity of the vestibular apparatus, LASV antigen was detected in vestibular hair cells, the underlying stromal tissue, and vestibular nerve (VN) fibers during both the acute and convalescent phases of infection. Antigen distribution was notably more extensive and intense in the convalescent phase (**Figure 6M–M”, N–N”**).

**Figure 6.**
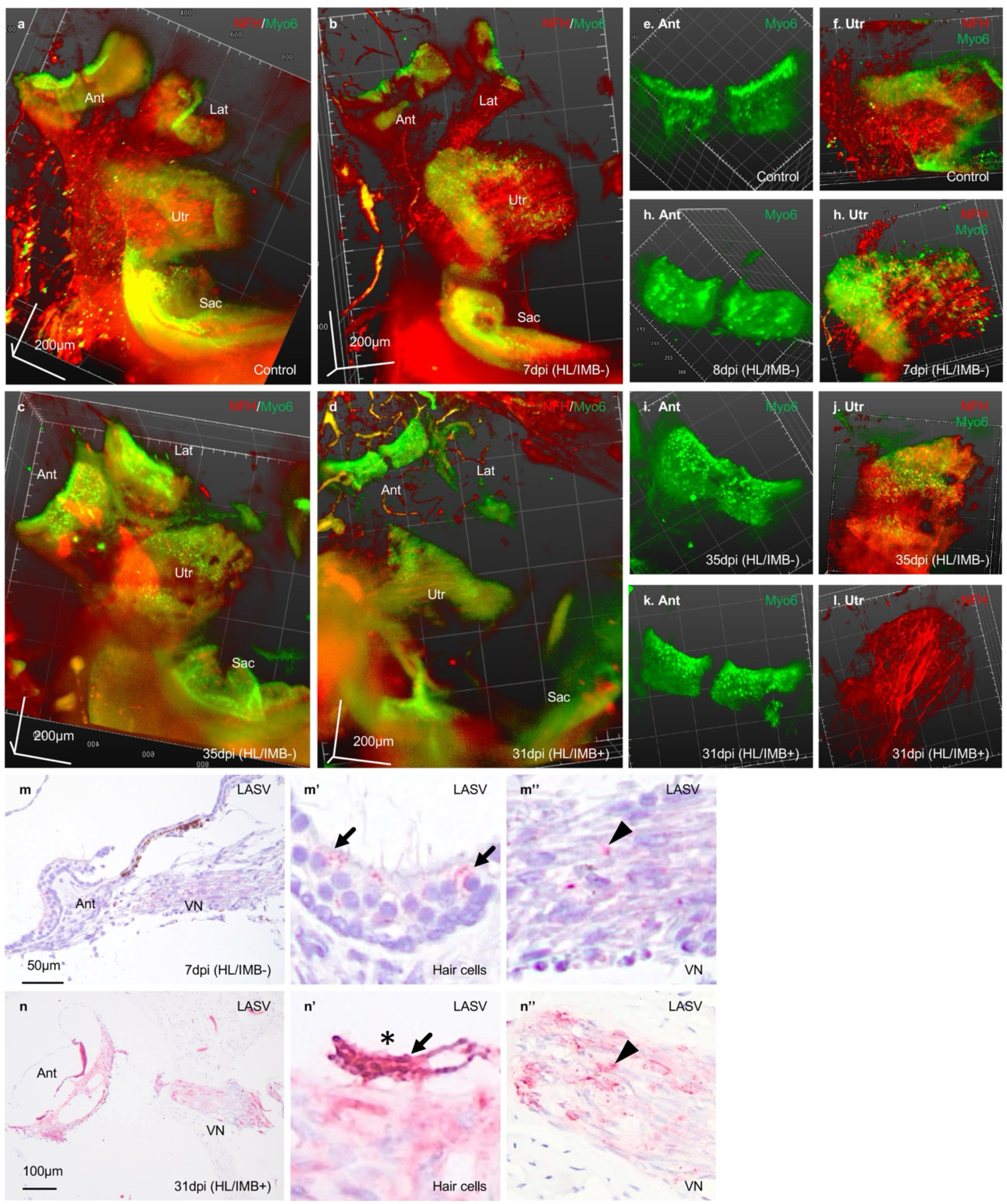
Vestibular hair cells and Lassa virus (LASV) distribution. 3D low-magnification view of the vestibular hair cells in **(A)** control, **(B)** 7 dpi, **(C)** 35 dpi with no hearing loss and imbalance symptom (HL/IMB), and **(D)** 31 dpi with HL/IMB. Hair cells in the cristae of the anterior semicircular canal (Ant) and maculae of the utricle (Utr) in **(E, F)** control, **(G**) 8 dpi, **(H)** 7 dpi, **(I, J)** 35 dpi without HL/IMB, and **(K, L)** 31 dpi with HL/IMB are shown in higher magnification. Immunohistochemistry of LASV in Ant and vestibular nerve (VN) fibers in **(M–M”)** 7 dpi and **(N–N”)** 31 dpi with HL/IMB. Arrows, hair cells in Ant with LASV antigen. Arrowheads, VN fibers with LASV antigen. Asterisks indicate detached hair cell layer.

In the cochlea of the mice without HL/IMB, CD3^+^ T-lymphocyte infiltration was minimal in the spiral ganglion or the distal cochlear portion of the CN, with consistent NFH^+^ reactivity in CN fibers and minimal presence of the LASV antigen (**Figure 7A–L**). In contrast, in mice with HL/IMB, numerous CD3^+^ T-lymphocytes infiltrated the distal portion of CN, also where the NFH immunoreactivity was reduced (**Figure 7M–P**). In the proximal portion of the CN within the internal acoustic meatus (IAM) (**Supplementary Figure 7A, B**), LASV antigen was localized abundantly in the nerve fibers in both the acute and convalescent phases (**Supplementary Figure 7C–E**), while NFH^+^ immunoreactivity was consistent only in the acute phase (**Supplementary Figure 7F–H**).

**Figure 7.**
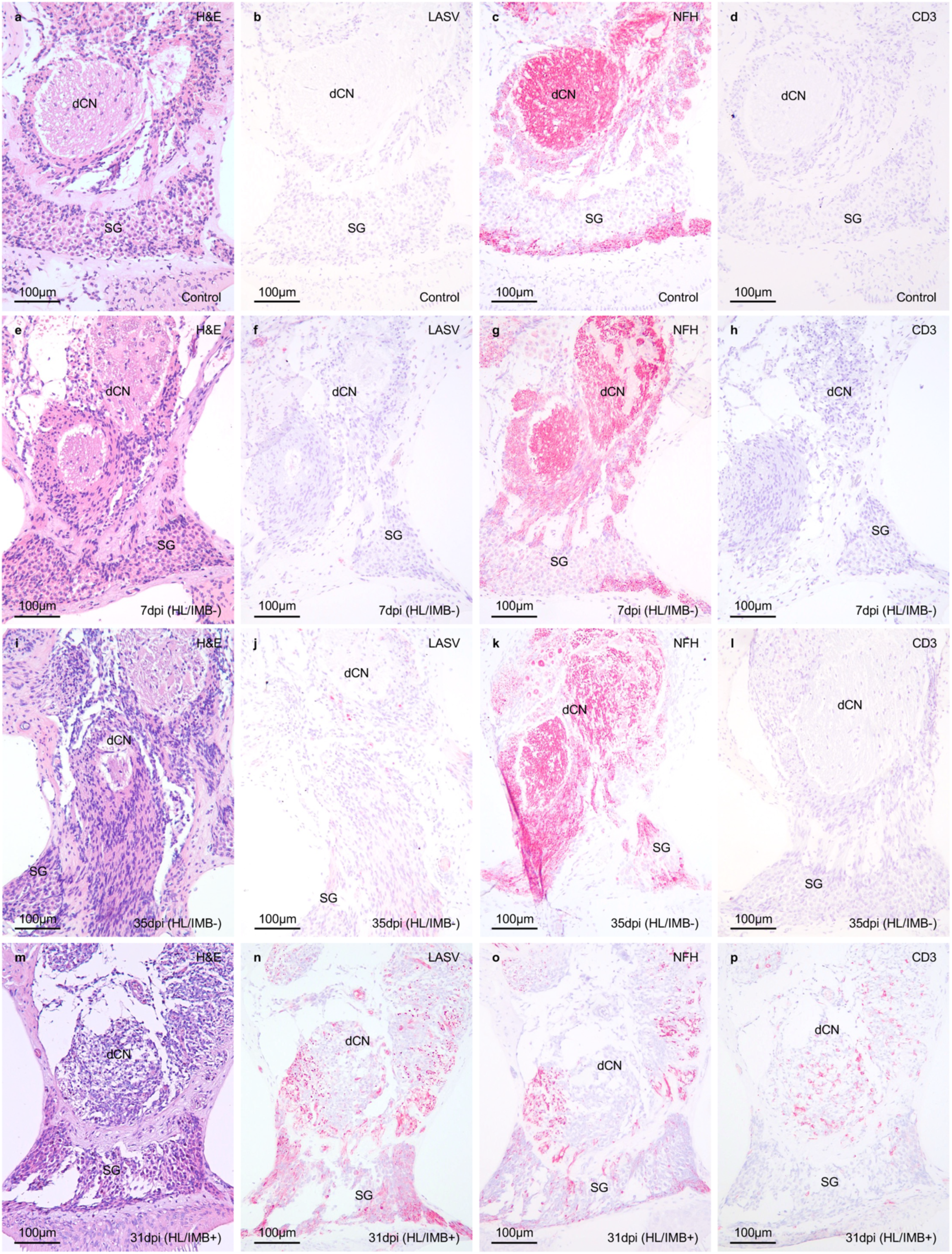
Lassa virus (LASV) distribution and changes of neurofilament heavy chain (NFH) localization with T-lymphocyte infiltration in cochlea nerve (CN). H&E-stained or immunohistochemistry of LASV, NFH, and CD3 in serial sections showing the distal portion of CN (dCN) passing through the cochlear modiolus and spiral ganglion (SG) in **(A–D)** control, **(E–H)** 7 dpi, **(I–L)** 35 dpi without hearing loss and imbalance symptom (HL/IMB), and **(M–P)** 31 dpi with HL/IMB.

## Discussion

In our LF mouse model, the onset of hearing loss and imbalance (HL/IMB) during the convalescent phase correlated with widespread LASV dissemination beyond the vasculature into neural and stromal compartments—most notably the stria vascularis, eighth cranial nerve (cochlear and vestibular branches), spiral ganglion cells (SGCs), and vestibular ganglion cells (VGCs). These findings highlight a distinct pathogenic mechanism for LASV, differing from other neurotropic viruses such as HSV or VZV which typically cause acute inner ear damage through direct cytopathic effects on hair cells or ganglion cells, or through reactivation of latent infection ^9,13,20–23^. In contrast, LASV appears to induce delayed-onset pathogenesis, characterized initially by endothelial cell-specific tropism during the acute phase, and subsequently by secondary neurotropic spread during the convalescent phase. Previous studies have identified endothelial cells as key LASV targets, leading to increased vascular permeability and plasma leakage, hallmark features of viral hemorrhagic fever observed in both animal models and humans ^24,25^. We propose that during the acute phase, LASV compromises the vascular barrier in the inner ear, facilitating antigen leakage into surrounding stromal tissues. This disruption may subsequently enable viral access to neural structures in the inner ear, thereby triggering neurotropic infection and immune-mediated tissue injury during the recovery period. Moreover, damage to the stria vascularis, which plays a role in producing endolymph, may disrupt the delicate homeostasis of endolymph, contributing further to audiovestibular dysfunction. The tissue detachment and absence of immunolabeling in inner ear specimens from the convalescent phase likely reflects structural damages to both vascular and neural elements as a consequence of LASV infection.

Our findings demonstrate that vestibular hair cells, VN, and VGCs are direct targets of LASV during the acute phase, as evidenced by LASV antigen detection in these tissues. Despite the presence of viral antigens, these vestibular cells showed minimal damage. This observation suggests that LASV can persist in these cells without inducing cytopathic effects. Among these cell types, VGCs exhibited particularly high levels of LASV antigen, implicating these cells as potential reservoirs for viral persistence inducing chronic inflammatory responses. In fact, similar mechanisms of latent infections in the VGCs by HSV or VZV have been linked to vestibular neuritis and balance impairment ^26,27^. Thus, the persistence of LASV, even in the absence of apparent tissue damage, raises suspicion on potential subclinical neurotropism and its role in long-term sequelae of LF within the vestibular system. Furthermore, T-lymphocyte-mediated inflammation observed around the vestibular organs and associated neurons, combined with the presence of LASV and neuronal injury—as evidenced by disrupted immunoreaction of NFH — likely disrupts normal sensory neurotransmission involved in the maintenance of balance function. Hemorrhagic changes and T-lymphocyte infiltration in the perilymphatic space of cochlea and vestibule were not prominent during either the acute or convalescent phase and comparable to later time points (e.g., 60 dpi) ^15,18^. This implies that LASV persistence in the inner ear contributes to a chronic T-lymphocyte-mediated inflammatory response, exacerbating long-term audiovestibular tissue damage and dysfunction.

In contrast to the vestibular organs, the CN and SGCs in the cochlea exhibited more pronounced degeneration following LASV infection, highlighting a striking contrast in susceptibility. We speculate that the amplification of LASV drives SGC degeneration and CN fiber damage, as evidenced by a marked reduction in NFH expression. Unlike other neurotropic viruses such as HSV and VZV which establish latency in SGCs as long-term reservoirs for reactivation ^20,22^, SGCs are not sites of viral persistence in LASV infection. SGC degeneration was observed before the convalescent phase and in the absence of T-lymphocyte infiltration around the SGCs. T-lymphocyte infiltration was most prominent in regions adjacent to CN fibers without NFH expression, suggesting that early axonal damage acts as a primary event, with host immune responses inducing secondary inflammation and tissue degeneration. This is supported by our prior study showing that in mice depleted of CD4^+^ T cells, LASV infection did not induce hearing loss, and SGC degeneration was attenuated ^17^. These findings indicate that LASV-induced hearing loss is driven by irreversible neurodegenerative pathology, while vestibular dysfunction may involve a different subtle mechanism.

During the acute phase, LASV was observed in the proximal portion of the CN, the segment that traverses the internal auditory canal adjacent to the superior and inferior vestibular ganglion. In contrast, LASV was not observed in the distal portion of the CN within the cochlea at this early stage. During the convalescent phase, however, LASV was observed migrating into the SGCs and distal CN fibers that innervate cochlear hair cells. These spatiotemporal changes suggest that LASV propagate from the central- to the peripheral regions of the auditory pathway, likely via anterograde axonal transport along neuronal fibers, reaching the peripheral auditory sensory apparatus. LASV is detected in the cerebrospinal fluid (CSF) and brainstem in both animal models and humans, causing encephalitis in severe LF human cases ^18,25,28^. The internal acoustic meatus (IAM) is directly connected to CSF via the subarachnoid space at the cerebellopontine angle ^29^. The anatomical configuration of the IAM, which is filled with CSF and houses the proximal CN and vestibular ganglion likely facilitates direct LASV infection. Corresponding with the spread of viral antigen, there was a notable loss of continuous neurofilament heavy chain (NFH) labeling in CN fibers indicative of axonal injury. In particular, there was a reduction of NFH-positive fibers innervating cochlear hair cells. We speculate that these fibers are important for the structural integrity of the organ of Corti. We observed detachment of hair cell layers during manipulations for tissue clearing and histological processing only in temporal bones from LASV-infected animals, reflecting physical degradation of neural support elements. LASV has been reported to infect the central nervous system and the eighth cranial nerve ^15,18,25^; however, there are no documented cases of its involvement in other cranial nerves. In comparison, highly neurotropic viruses such as HSV and VZV are known to directly infect the inner ear ganglion together with the geniculate ganglion, often leading to simultaneous audiovestibular- and facial nerve disorders ^20–23^. Considering that the facial nerve passes through the IAM where LASV antigen spreads via CSF, the lack of facial nerve involvement in the LF model mice suggests that LASV has a tropism toward audiovestibular neurofibers. Or perhaps the primary route of virus dissemination within the inner ear is via the bloodstream like in the mumps virus which does not infect the facial nerve ^30,31^. The inner ear is supplied by the labyrinthine artery which typically arises from the anterior inferior cerebellar artery, a branch of the basilar artery ^32^ . The complex and delicate microvascular network of the stria vascularis may be particularly susceptible to virus accumulation facilitating LASV antigen access to the inner ear nerve system, such as in mumps virus and cytomegalovirus ^12,33^. The LASV localization observed along the CN and VN fibers in our model suggests that LASV possesses neurotropic properties. Further studies are needed to determine whether LASV is capable of ascending from the VGCs through the VN and into the central nervous system via a retrograde neural route.

Our LF mouse model is the only mouse model that reproduces both HL and IMB at high prevalence following viral infection, while recapitulating multiple features of human LF. A unique strength of our study is the integration of 3D light-sheet imaging, 2D histology, and behavioral assessments, allowing us to correlate the spatiotemporal distribution of inner ear pathology with functional deficits in individual mice. Altogether, we propose a hypothetical pathogenesis mechanism of LASV-induced audiovestibular dysfunction as follows: 1) During the acute phase, bloodstream-derived LASV infects endothelial cells, inner ear sensory organs, and the eighth cranial nerves. 2) During the convalescent phase, viral dissemination via axonal transport, combined with viral amplification in SGCs and VGCs leads to neurofilament disruption. 3) In the cochlea, LASV replication, combined with T-lymphocyte-mediated inflammation, induces degeneration of CN fibers and SGCs, resulting in irreversible SNHL. 4) In the vestibular apparatus, persistent LASV infection in VGCs triggers chronic inflammation contributing to prolonged vestibular dysfunction. Our data suggest that SGC degeneration occurs within five weeks post-infection, underscoring the importance of early intervention. These findings emphasize the importance of prophylactic vaccination to minimize the risk of audiovestibular sequelae in LF patients. Further studies should focus on elucidating the molecular immune mechanisms underlying LASV-induced neural injury, as well as characterizing the cellular heterogeneity and pathophysiological roles of VGCs, which may provide novel targets for therapeutic and prevention strategies.

## Acknowledgement

This work was supported by the National Institutes of Health (R01 AI129198, R01 DC021542, K99 AI156012), Institute for Human Infections and Immunity at the University of Texas Medical Branch, John S. Dunn Endowment to SP. M.H.S. was supported by the Uehara Memorial Foundation, Astellas Foundation for Research on Metabolic Disorder, and the Mclaughlin endowment postdoctoral fellowship. T.S. was supported by Overseas research fellowship from Japan Society for the Promotion of Science. We thank the Histopathology Core at UTMB for technical support.

## References

1. World Health Organization (WHO). Lassa fever. https://www.who.int/en/news-room/fact-sheets/detail/lassa-fever (2024).

2. Reyna, R. A. et al. The Importance of Lassa Fever and Its Disease Management in West Africa. Viruses 16, *266* (2024).

3. Cummins, D. et al. Acute sensorineural deafness in Lassa fever. JAMA 264, 2093–2096 (1990).

4. Ficenec, S. C. et al. Lassa fever-induced hearing loss: The neglected disability of hemorrhagic fever. Int. J. Infect. Dis. 100, 82–87 (2020).

5. Olusanya, B. O., Neumann, K. J. & Saunders, J. E. The global burden of disabling hearing impairment: a call to action. Bull. World Health Organ. 92, 367–373 (2014).

6. Redding, D. W. et al. Geographical drivers and climate-linked dynamics of Lassa fever in Nigeria. Nat. Commun. 12, 5759 (2021).

7. Shi, X., Liu, X. & Sun, Y. The Pathogenesis of Cytomegalovirus and Other Viruses Associated with Hearing Loss: Recent Updates. Viruses 15, 1385 (2023).

8. Shao, M. et al. Sudden deafness as an initial presentation of varicella: case report and literature review. Ann. Palliat. Med. 10, 5891–5896 (2021).

9. Cohen, B. E., Durstenfeld, A. & Roehm, P. C. Viral causes of hearing loss: A review for hearing health professionals. Trends Hear. 18, 2331216514541361 (2014).

10. Everberg, B. G. Deafness following mumps. Acta Otolaryngol. 48, 397–403 (1957).

11. Nomura, Y., Kurata, T. & Saito, K. Cochlear changes after herpes simplex virus infection. Acta Otolaryngol. 99, 419–427 (1985).

12. Tanaka, K., Fukuda, S., Suenaga, T. & Terayama, Y. Experimental mumps virus-induced labyrinthitis: Immunohistochemical and ultrastructural studies. Acta Otolaryngol. Suppl. 456, 98–105 (1988).

13. Esaki, S. et al. Auditory and vestibular defects induced by experimental labyrinthitis following herpes simplex virus in mice. Acta Otolaryngol. 131, 684–691 (2011).

14. Cashman, K. A. et al. Immune-mediated systemic vasculitis as the proposed cause of sudden-onset sensorineural hearing loss following lassa virus exposure in cynomolgus macaques. mBio 9, e01896–18 (2018).

15. Suzuki, T. et al. Pathological insights into lassa virus-induced vestibular dysfunction in mice: Histopathological analysis of the inner ear vestibular apparatus. J. Infect. Dis. 231, 1074–1078 (2025).

16. Reyna, R. A. et al. Depletion of CD4 and CD8 T cells reduces acute disease and is not associated with hearing loss in ML29-infected STAT1-/- mice. Biomedicines 10, 2433 (2022).

17. Maruyama, J. et al. CD4 T-cell depletion prevents Lassa fever associated hearing loss in the mouse model. PLoS Pathog. 18, e1010557 (2022).

18. Yun, N. E. et al. Animal model of sensorineural hearing loss associated with Lassa virus infection. J. Virol. 90, 2920–2927 (2016).

19. Hama, H. et al. ScaleS: an optical clearing palette for biological imaging. Nat. Neurosci. 18, 1518–1529 (2015).

20. Schulz, P. et al. Highly variable distribution of HSV-1-specific DNA in human geniculate, vestibular and spiral ganglia. Neurosci. Lett. 252, 139–142 (1998).

21. Theil, D. et al. Prevalence of HSV-1 lat in human trigeminal, geniculate, and vestibular ganglia and its implication for cranial nerve syndromes. Brain Pathol. 11, 408–413 (2001).

22. Furuta, Y. et al. Detection of varicella-zoster virus DNA in human geniculate ganglia by polymerase chain reaction. J. Infect. Dis. 166, 1157–1159 (1992).

23. Grose, C., Bonthius, D. & Fifi, A. K. A. Chickenpox and the geniculate ganglion: facial nerve palsy, Ramsay Hunt syndrome and acyclovir treatment. Pediatr. Infect. Dis. J. 21, 615–617 (2002).

24. Shieh, W. J. et al. Pathology and pathogenesis of Lassa fever: Novel immunohistochemical findings in fatal cases and clinico-pathologic correlation. Clin. Infect. Dis. 74, 1821–1830 (2022).

25. Hensley, L. E. et al. Pathogenesis of lassa fever in cynomolgus macaques. Virol. J. 8, 205 (2011).

26. Arbusow, V. et al. Latency of herpes simplex virus type-1 in human geniculate and vestibular ganglia is associated with infiltration of CD8+ T cells. J. Med. Virol. 82, 1917– 1920 (2010).

27. Roehm, P. C. et al. Cultured vestibular ganglion neurons demonstrate latent HSV1 reactivation. Laryngoscope 121, 2268–2275 (2011).

28. Günther, S. et al. Lassa fever encephalopathy: Lassa virus in cerebrospinal fluid but not in serum. J. Infect. Dis. 184, 345–349 (2001).

29. Lescanne, E., Velut, S., Lefrancq, T. & Destrieux, C. The internal acoustic meatus and its meningeal layers: a microanatomical study. J. Neurosurg. 97, 1191–1197 (2002).

30. Endo, A., Izumi, H., Miyashita, M., Okubo, O. & Harada, K. Facial palsy associated with mumps parotitis. Pediatr. Infect. Dis. J. 20, 815–816 (2001).

31. Rubin, S., Eckhaus, M., Rennick, L. J., Bamford, C. G. G. & Duprex, W. P. Molecular biology, pathogenesis and pathology of mumps virus. J. Pathol. 235, 242–252 (2015).

32. Salgado-Lopez, L., Leonel, L. C. P., Aydin, S. O. & Peris-Celda, M. Surgical Anatomy of the Labyrinthine and Subarcuate Arteries and Clinical Implications. World Neurosurg. 141, e880–e887 (2020).

33. Gabrielli, L., et al. The auditory pathway in congenitally Cytomegalovirus-infected human fetuses. Int. J. Mol. Sci. 25, 2636 (2024).

