## Supplementary Information for "Spatiotemporal Mapping of Inner Ear Audiovestibular Dysfunction in a Murine Model of Lassa Fever"

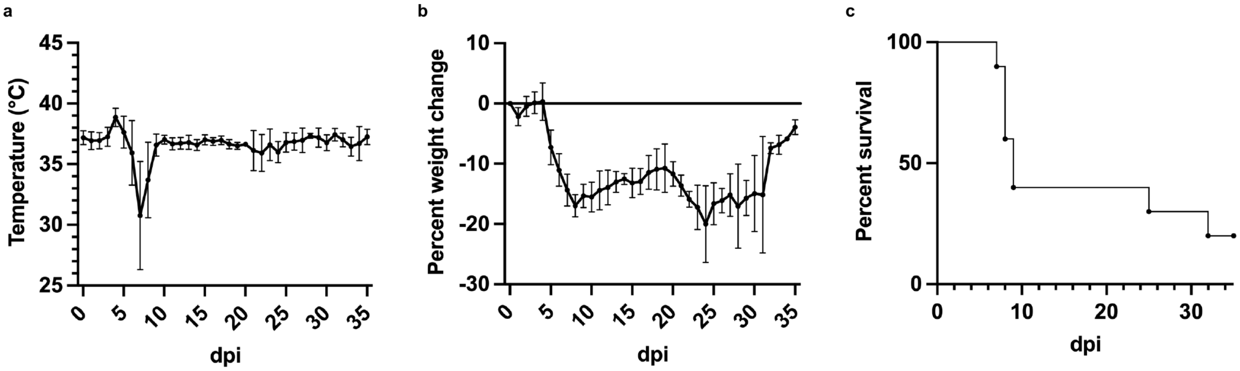


**Supplementary Figure 1. (A) Body temperature, (B) percent weight change, and (C) percent survival rate of Lassa virus-infected Stat1$^{-/-}$ mice.** $n = 10$. Data presented as mean ± SD.

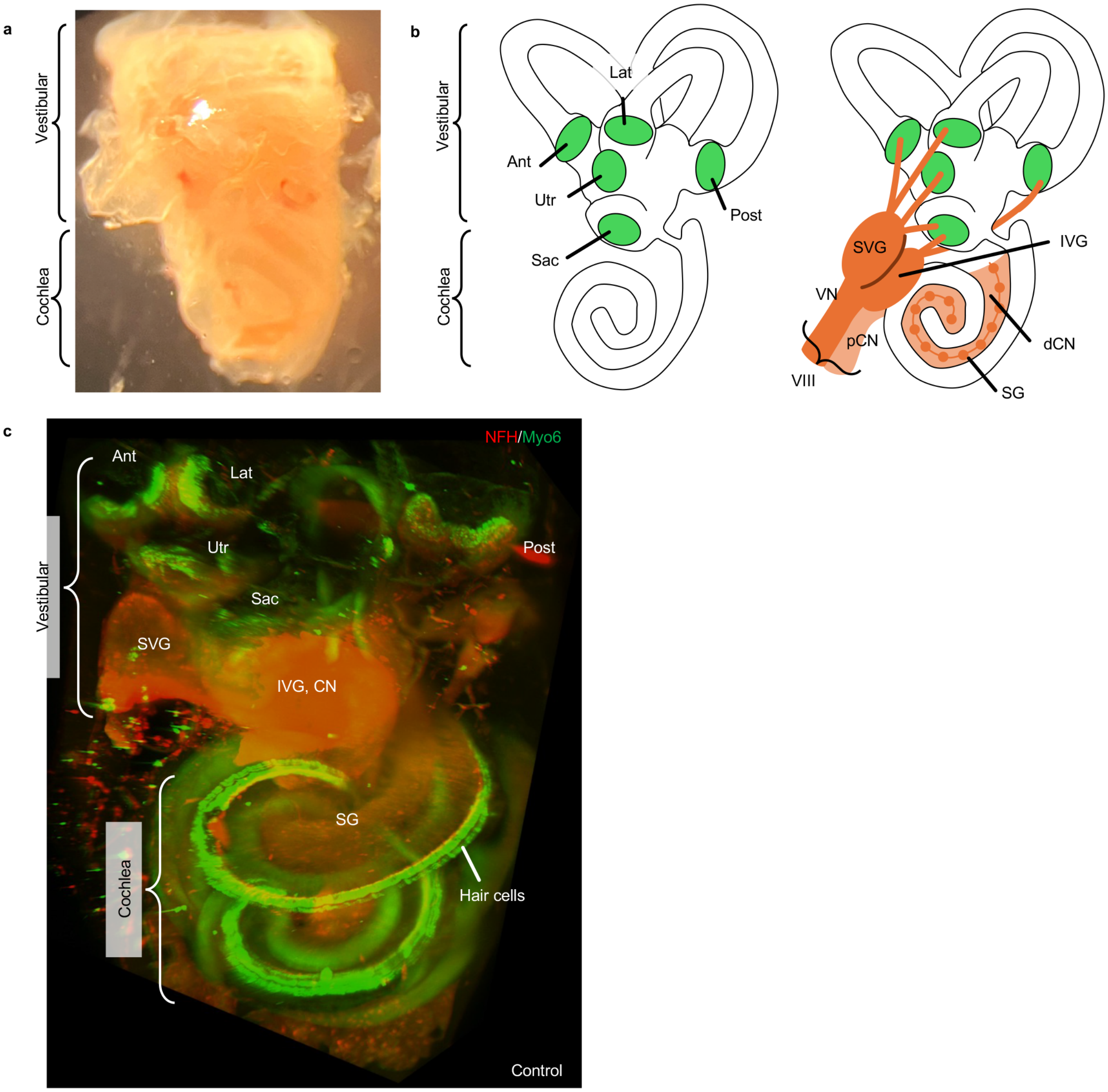



**Supplementary Figure 2. Overview of temporal bone and inner ear anatomy. (A)** Stereomicroscopic image of a temporal bone before decalcification. **(B)** Schematic diagram of inner ear structures, including the cristae of the anterior (Ant), lateral (Lat), and posterior (Post) semicircular canals, the maculae of the saccule (Sac) and the utricle (Utr), the superior (SVG) and inferior (IVG) vestibular ganglion, the spiral ganglion (SG), the vestibular nerve (VN), the cochlea nerve (CN), and the eighth cranial nerve (VIII). **(C)** 3D low-magnification view of the temporal bone of a control mouse labeled with anti-neurofilament heavy chain (NFH) and anti-Myo6 antibodies, acquired using a lightsheet microscope.

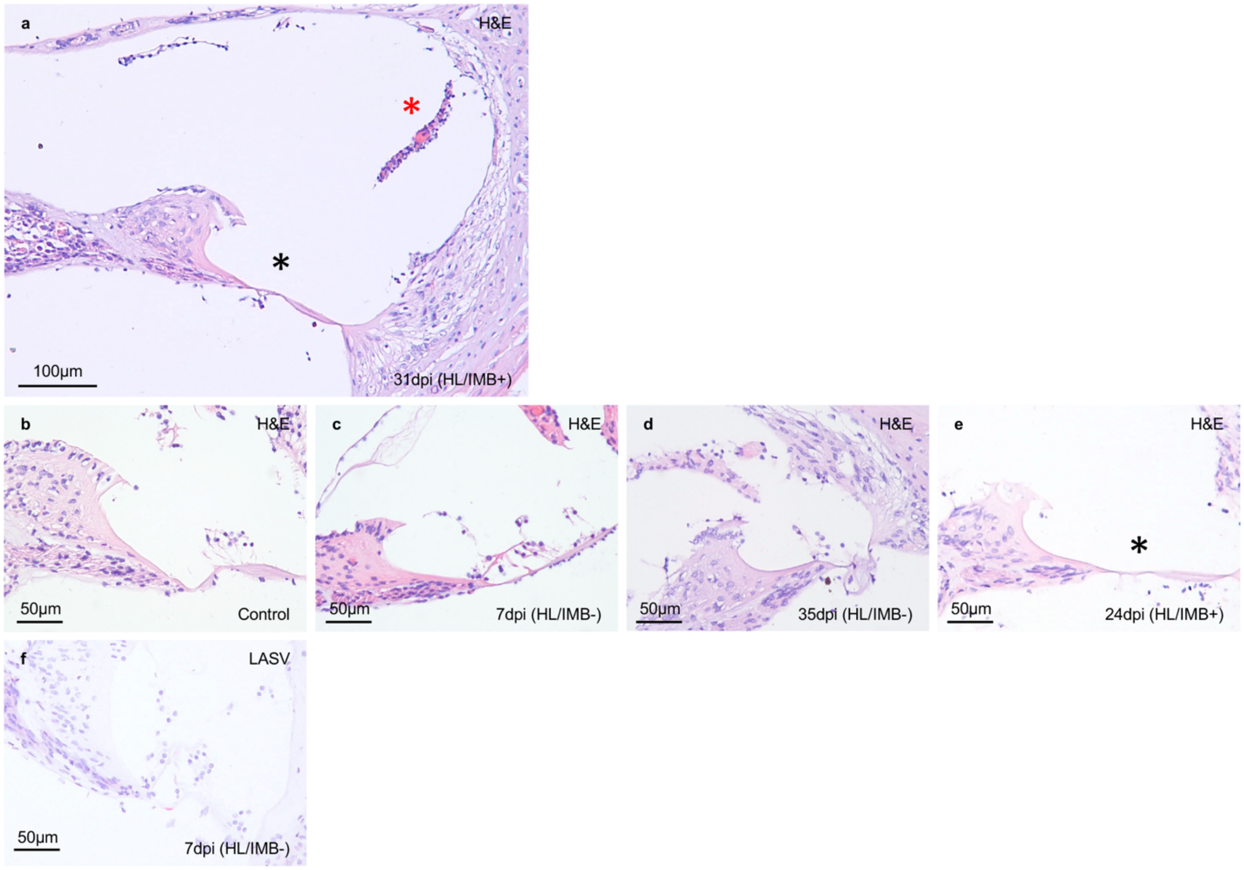


**Supplementary Figure 3. Histology of organ of Corti with tissue detachment.**
**(A)** H&E-stained histology of organ of Corti showing detachment of the stria vascularis (red asterisk) in a Lassa virus (LASV)-infected mouse at 31 dpi with hearing loss and imbalance (HL/IMB). H&E-stained histology of cochlea hair cells in **(B)** a control mouse, **(C)** a mouse at 7 dpi, **(D)** a mouse at 35 dpi without HL/IMB, and **(E)** a mouse at 24 dpi with HL/IMB. Black asterisks indicate detachment of hair cells. **(F)** Immunohistochemistry of LASV in organ of Corti in a mouse at 7 dpi.

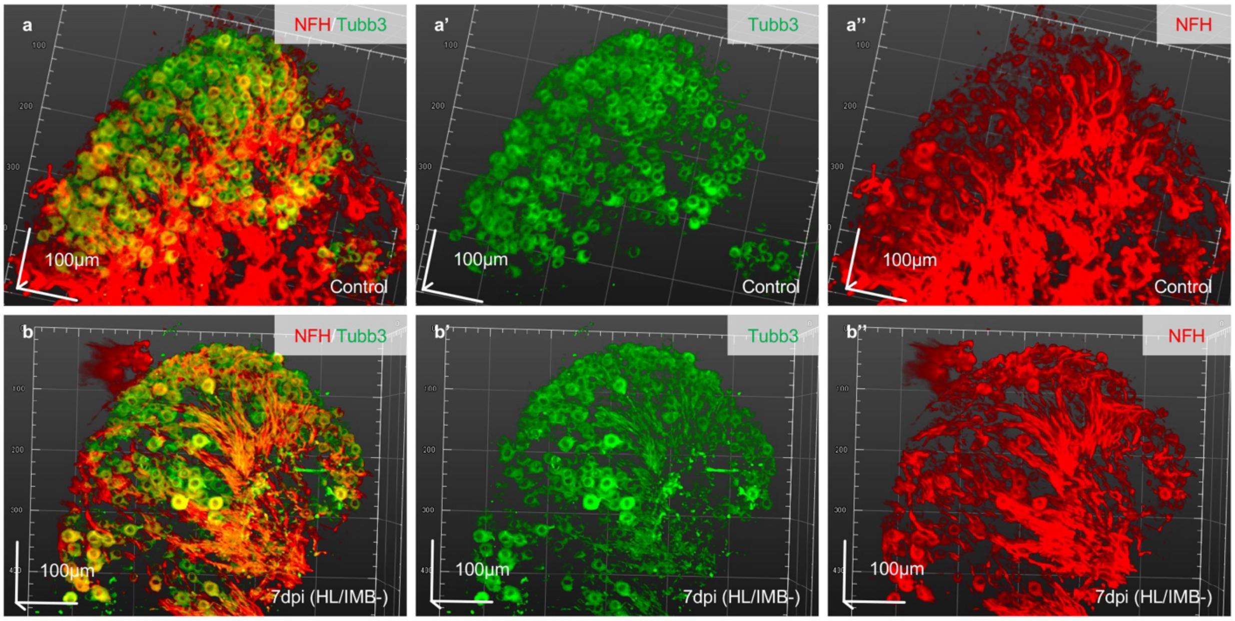


**Supplementary Figure 4. Vestibular ganglion cells labeled with anti-neurofilament heavy chain (NFH) and anti-βIII-tubulin (Tubb3) antibodies.**
3D views of the superior vestibular ganglion in **(A–A”)** a control mouse and **(B–B”)** a LASV-infected mouse at 7 dpi without hearing loss and imbalance (HL/IMB).

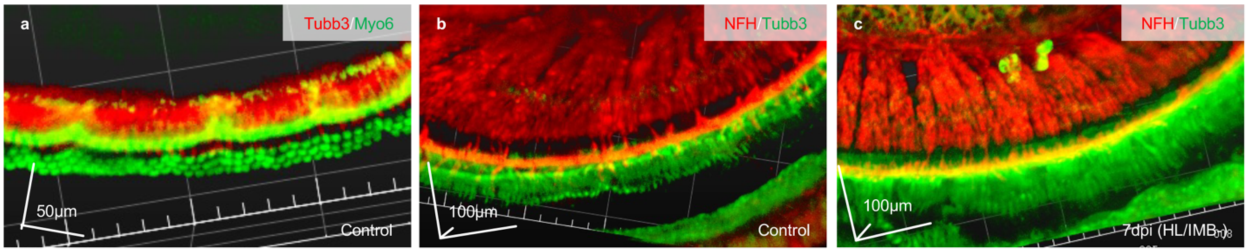


**Supplementary Figure 5. Cochlear hair cells and their innervating neuron projections labeled with anti-neurofilament heavy chain (NFH) and anti- βIII-tubulin (Tubb3) antibodies.**

3D views of the cochlear hair cell layer in **(A, B)** a control mouse and **(C)** a LASV-infected mouse at 7 dpi without hearing loss and imbalance (HL/IMB).

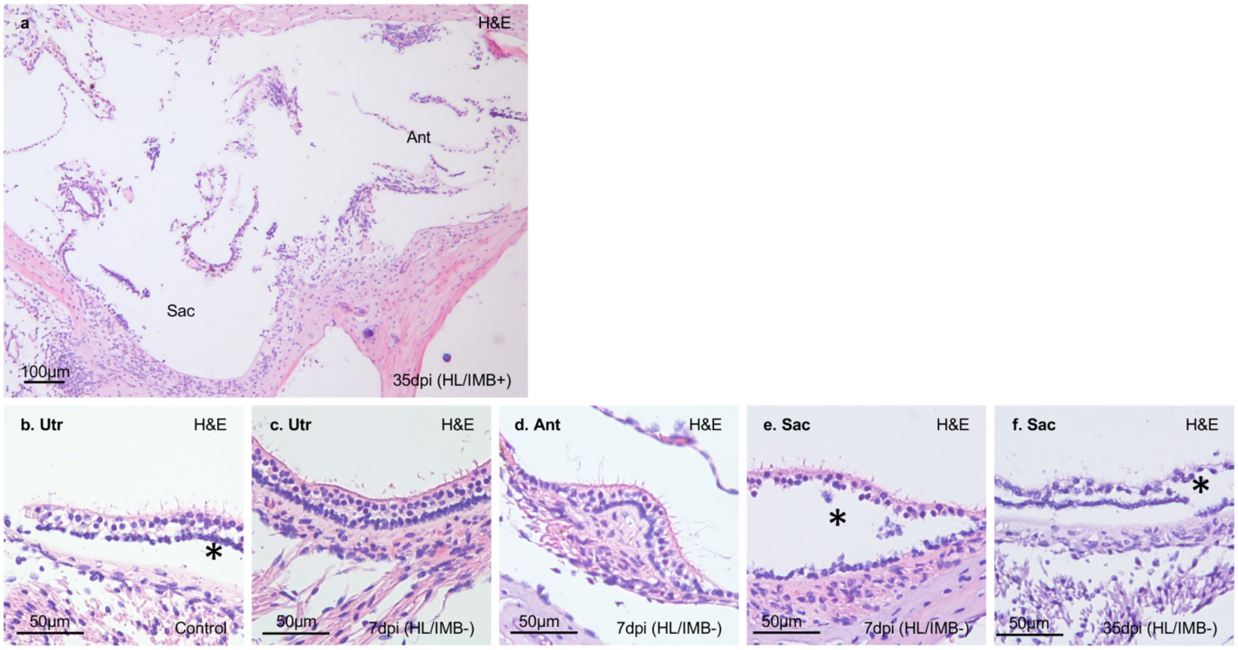


**Supplementary Figure 6. Histology of vestibular apparatus and hair cells with tissue detachment.**
**(A)** H&E-stained histology of vestibular showing extensive tissue detachment in a LASV-infected mouse at 35 dpi with hearing loss and imbalance (HL/IMB). H&E-stained histology of vestibular hair cells in **(B)** the maculae of the utricle (Utr) of control, **(C)** Utr of a mouse at 7 dpi, **(D)** the cristae of the anterior semicircular canals (Ant) of a mouse at 35 dpi without HL/IMB, **(E)** the maculae of the saccule (Sac) of a mouse at 7 dpi, and **(F)** Sac of a mouse at 35 dpi without HL/IMB. Asterisks indicate detachment of hair cells.

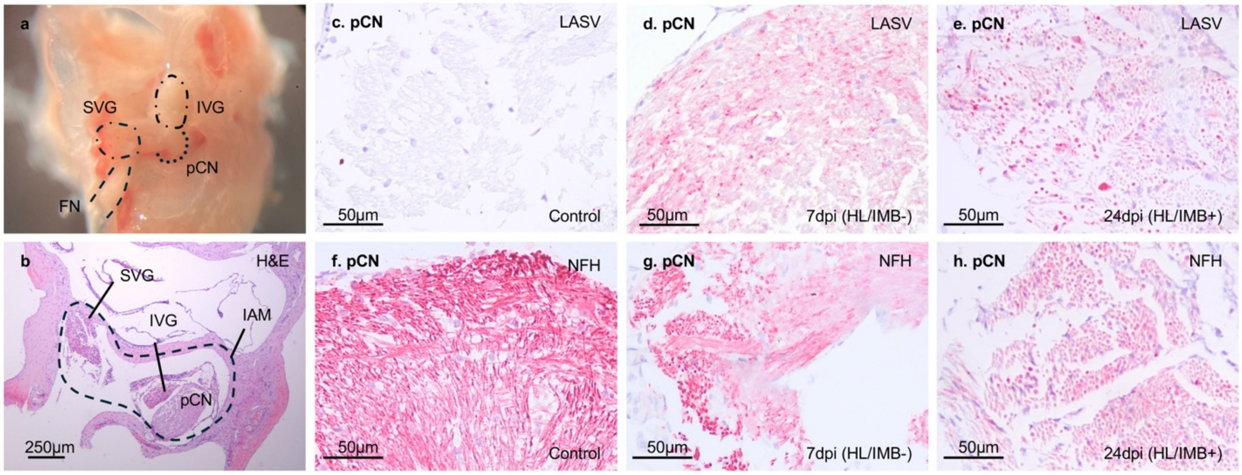


**Supplementary Figure 7. Lassa virus (LASV) distribution and changes of neurofilament heavy chain (NFH) localization in the proximal portion of cochlea nerve (CN).**

**(A)** Stereomicroscopic image of the proximal portion of CN (pCN), superior and inferior vestibular ganglion (SVG and IVG), and facial nerve (FN) passing through the internal acoustic meatus (IAM), and **(B)** H&E-stained histology corresponding to the region shown in (A). Immunohistochemistry of LASV and NFH in the pCN in **(C, F)** a control mouse, **(D, G)** a mouse at 7 dpi, **(E, H)** a mouse at 24 dpi with hearing loss and imbalance (HL/IMB).
